# Handling missing background CpGs in MSA-based DunedinPACE using 196 paired blood measurements

**DOI:** 10.64898/2026.12.13.773730

**Authors:** Tatsuma Shoji, Ryo Nakaki

## Abstract

The Methylation Screening Array lacks over half the background CpGs used to normalize DunedinPACE. This study compared omission, replacement with fixed reference values, and prediction of each specimen’s missing distribution in 158 development and 38 validation pairs. After masking matched array coverage and quality-control losses in validation EPICv2 profiles, mean absolute errors were 0.0036, 0.0883 and 0.0423, respectively. In measured pairs, individual prediction best matched fixed-reference EPICv2 scores. Omission best preserved scores under the observed array design. Selective loss of low-reference sites in five public profiles slightly favored replacement, indicating that the missing sites and intended comparator matter.

## Introduction

DunedinPACE estimates the pace of biological aging from blood DNA methylation. Its 173 weighted CpGs are quantile-normalized with 19,827 background CpGs against a reference distribution from the Dunedin Study, termed Gold [1,2]. A scoring CpG can therefore retain its measured methylation value yet acquire a different normalized value when the composition of the background changes. The Infinium Methylation Screening Array (MSA) B1 manifest includes 171 of the scoring CpGs and only 9,488 of the background CpGs [3].

Previous work calibrated computed MSA scores against MethylationEPIC v2.0 (EPICv2) scores in paired specimens [4]. Seale and colleagues used stable probes and robust calibration to transfer DunedinPACE between EPICv1 and MSA [5]. This study asked which background treatment preserves the score of a specimen when MSA coverage is imposed on its own EPICv2 measurement. It also tested whether the same treatment reproduced scores from a separate, measured EPICv2 array.

## Methods

The Japanese development and validation groups retained their published allocation of 166 and 48 participants, respectively [4,6]. Ten specimens (2 and 8) lacked paired matrix entries and eight (6 and 2) lacked supported specimen identity, leaving 158 and 38 verified blood pairs. The respective mean ages were 47.0 and 51.0 years, with 91 and 19 men. The groups occupied four and one MSA chips and 26 and 18 EPICv2 chips, with no chips shared between groups. The analysis used quality-control (QC) masked, pre-imputation SeSAMe beta values and averaged surviving replicate probes for each CpG [7].

Three methods used the published scoring coefficients and replaced missing scoring CpGs with the same locus-specific Gold values [2]. Method 1 (omission) normalized measured background sites and all scoring sites to the Gold distribution restricted to the corresponding sites. Method 2 (fixed Gold) filled missing background sites with their Gold values before normalizing the full panel. Method 3 (individual prediction) predicted the distribution of missing background values from CpGs measured on MSA. In each training set, 3,000 non-scoring CpGs were selected from the MSA catalog. Their first 20 principal components entered a ridge regression predicting 201 quantiles of the off-array background in paired EPICv2 profiles. The model supplied values matching this predicted distribution for normalization. Prediction provided one distribution for the entire block of missing sites.

The prediction target included 10,338 sites in the original annotation. One additional site absent from B1 and on-array QC losses received fixed Gold. For the training target, missing EPICv2 values were filled with Gold (17.3% of target entries). Development predictions were made by leaving out one MSA chip at a time. Probe selection, scaling and coefficient fitting used only the remaining specimens. The model fitted to all 158 development pairs was then applied without adjustment to the 38 validation MSA profiles (Additional file 1).

Two comparators were calculated from measured EPICv2 profiles, using either fixed Gold or observed background sites. For the within-specimen experiment, the starting score used all observed EPICv2 backgrounds. The masking experiment hid sites absent from MSA, alone or together with the background sites lost to QC in the matching MSA profile. The EPICv2 scoring-site inputs were held constant. Method 3 used predictors from the measured MSA profile of the same specimen. In a sensitivity analysis, the starting panel included all 20,000 sites after Gold completion. Five public blood profiles from the DunedinPACE package (HumanMethylation450, GSE55763 [2,8,9]) supplied an additional masking experiment for methods 1 and 2.

Outcomes were mean absolute error (MAE) and agreement on whether the score was above 1.0 or at or below 1.0. Paired differences were estimated with percentile bootstrap intervals, resampling specimens 20,000 times for measured arrays and 5,000 times for masks. The intervals condition on fitted predictions and chips. Combined results preserve group sizes and pool out-of-fold development scores with held-out validation scores. Additional files 2–4 give aggregate estimates, figures and code.

## Results

Against fixed-Gold EPICv2, validation MAEs for omission, fixed Gold and individual prediction were 0.0475, 0.0598 and 0.0407. The numbers on the same side of 1.0 were 31, 26 and 33 of 38 (Fig. 1). Switching from omission to individual prediction gained agreement in three specimens and lost it in one. The paired MAE difference was −0.0068 (95% confidence interval [CI] −0.0126 to −0.0007). Against observed-background EPICv2, the corresponding MAEs were 0.0399, 0.0771 and 0.0417, with agreement in 31, 22 and 29 specimens. The difference between individual prediction and omission was +0.0018 (95% CI −0.0047 to +0.0082). In development, the ranking by MAE was the same for each comparator (fixed-Gold EPICv2, 0.0401, 0.0757 and 0.0394, and observed-background EPICv2, 0.0389, 0.0961 and 0.0445).

**Figure 1.**
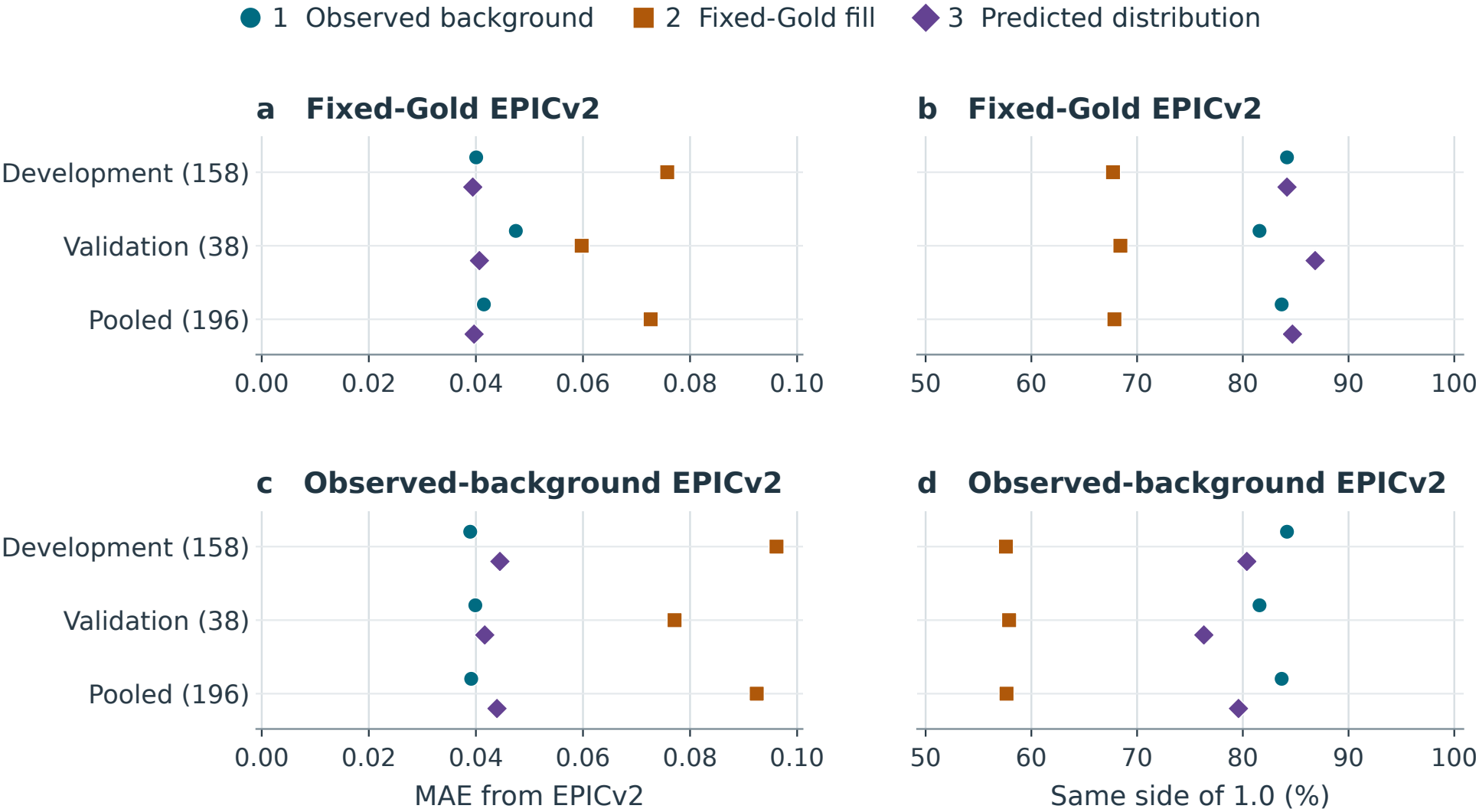
Agreement between MSA and EPICv2 in paired blood specimens. Panels a and b compare the three MSA methods with fixed-Gold EPICv2. Panels c and d use observed-background EPICv2. Panels a and c show the mean absolute error. Panels b and d show the proportion on the same side of 1.0. Development estimates are out-of-fold. Validation estimates use a model fitted to all 158 development pairs.

Each of four models trained after withholding a different development MSA chip gave a lower validation MAE than omission against fixed-Gold EPICv2 and a higher MAE against observed-background EPICv2. In validation, 24, 11 and 20 MSA scores exceeded 1.0 under the three methods, compared with 21 fixed-Gold and 25 observed-background EPICv2 scores. The score densities appear in Additional file 3, Fig. S1.

When both structural and QC losses were imposed on the validation EPICv2 profiles, MAEs from the pre-mask score were 0.0036, 0.0883 and 0.0423 (Fig. 2). Omission preserved the side of 1.0 for 37/38 specimens, fixed Gold for 23/38 and individual prediction for 30/38. The corresponding development MAEs were 0.0056, 0.0851 and 0.0339, with agreement in 157, 104 and 131 of 158. Across 196 pairs, omission preserved agreement in 194, compared with 127 for fixed Gold and 161 for individual prediction. Structural masking alone gave nearly identical results. With all 20,000 starting sites completed using Gold, pooled MAEs were 0.0049, 0.0753 and 0.0062, while agreement counts were 188, 142 and 190.

**Figure 2.**
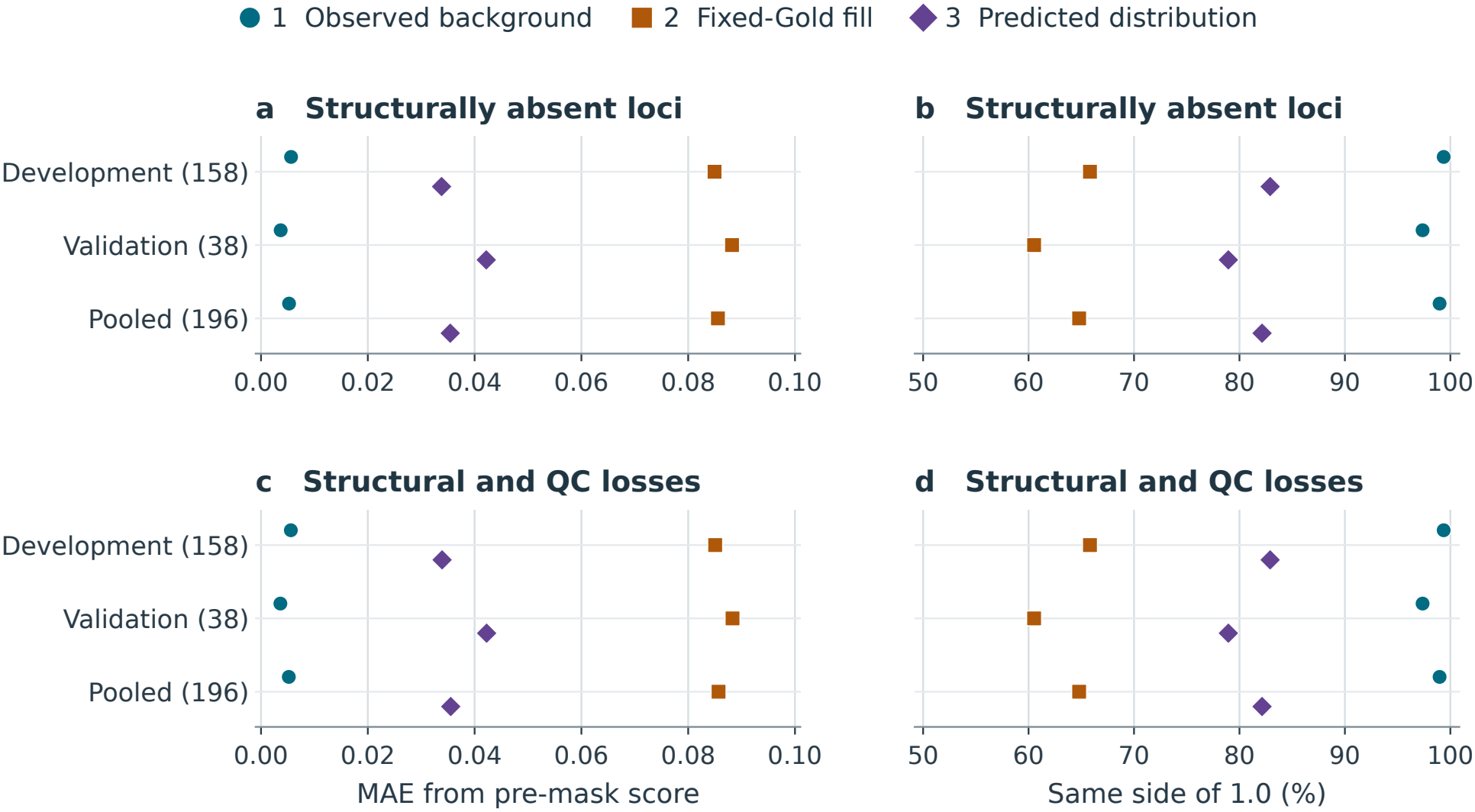
Preservation of EPICv2 scores after masking MSA background sites. Panels a and b hide background sites absent from MSA. Panels c and d also hide background sites lost to QC in the paired MSA measurement. Panels a and c show absolute error averaged across specimens. Panels b and d show agreement with the pre-mask classification at 1.0. Each specimen’s starting score uses the observed EPICv2 background.

In the five public profiles, masking the 10,315 observable background CpGs absent from MSA gave MAEs of 0.00745 for omission and 0.13009 for fixed Gold. Agreement with the original classification was 5/5 and 2/5, respectively. Omission had the lower MAE in all 200 random masks of the same size. Its average MAE was also lower at each random masking fraction tested (10%, 25%, 50% and 75%). Masking the same number of sites selected for the lowest Gold values yielded 0.04946 for omission and 0.04904 for fixed Gold (4/5 and 5/5 remained on the same side of 1.0). These profiles lacked paired MSA measurements for individual prediction (Additional file 2, Table S10 and Additional file 3, Fig. S2).

## Discussion

Within each specimen, masking held the EPICv2 scoring-site inputs and the pre-mask measurement fixed while the normalization background changed. Individual background prediction also used signals from the paired MSA. Under the actual MSA coverage pattern, omitting missing background sites preserved both the score and its side of 1.0 in nearly every specimen. Replacing thousands of sites with the same locus-specific values across people shifted the validation distribution downwards. Paired agreement identifies classifications that change even when two score distributions appear similar.

Individual prediction has a practical application when historical scores were generated with fixed-Gold EPICv2. Its training target also included Gold at sites missing from EPICv2. This common feature could explain why its advantage depended on the chosen comparator.

Interpretation is limited by the single validation MSA chip, the different processing sites and recorded EPICv2 lots between groups, and the reuse of previously studied specimens. The between-group difference in the MAE advantage of individual prediction over omission against fixed-Gold EPICv2 was −0.0062 on the prediction-minus-omission scale (95% CI −0.0125 to +0.0004). These data cannot separate population effects from processing effects. EPICv2 also has missing sites. Agreement with either EPICv2 implementation and agreement at 1.0 measure technical reproducibility. Clinical outcomes and longitudinal physiological change were not assessed. The public experiment comprised five specimens.

For the structural and QC missingness observed on MSA, normalizing with measured background CpGs alone was the best of the three methods for preserving an individual’s pre-mask DunedinPACE. When the objective was to reproduce existing fixed-Gold EPICv2 scores, specimen-specific background prediction was a useful candidate. In five public profiles, selectively masking low-Gold sites slightly favored fixed-Gold replacement over omission. Decisions about whether and how to fill missing background CpGs should therefore consider both which sites are missing and which score the analysis is intended to reproduce.

## Supporting information

Additional file 4. Analysis code and aggregate data

## Abbreviations

CI: confidence interval
CpG: cytosine–phosphate–guanine
EPICv2: Infinium MethylationEPIC v2.0 BeadChip
MAE: mean absolute error
MSA: Infinium Methylation Screening Array
QC: quality control.

## Declarations

### Ethics approval and consent to participate

The Shiba Palace Clinic Institutional Review Board approved the parent study of the 158 development specimens. Participants provided written informed consent [6]. The 38 validation specimens came from a protocol approved by the Asia–Oceania Anti-Aging Promotion Association Ethics Review Committee (AOAAPA22-001, 27 May 2022), which specified written informed consent [6]. Consent covered this secondary analysis and publication of aggregate results in both groups. The public profiles came from the LOLIPOP study, approved by the NRES Committee – London Fulham (07/H0712/150) [8,9].

### Consent for publication

Not applicable. Only aggregate results are reported.

### Availability of data and materials

The reference, public examples and MSA manifest are available from the DunedinPACE repository [2], Illumina [3] and GEO series GSE55763 [9]. Aggregate results, supplementary figures and analysis code are provided in Additional files 2–4. Requests for the paired Japanese methylation data may be addressed to the corresponding author and are subject to the data custodians’ conditions.

### Authors’ contributions

TS designed the comparisons, analyzed and interpreted the data, and drafted the manuscript. RN reviewed the final draft and provided comments on the interpretation of the results. Both authors approved the manuscript for posting.

## Acknowledgements

The authors thank the participants and investigators of the parent studies and the developers who made the reference software and example data available. OpenAI Codex assisted with analysis code, figures and manuscript drafting.

## Additional files

Additional file 1 (PDF). Supplementary methods for paired measurements, scoring, model fitting, masks and verification.

Additional file 2 (ZIP containing XLSX and CSV). Supplementary tables of group characteristics, array agreement, public and within-specimen masking experiments, and sensitivity analyses.

Additional file 3 (PDF). Figure S1 shows group-specific score distributions. Figure S2 shows the effects of missingness in the five public profiles.

Additional file 4 (ZIP). Analysis and figure code, aggregate data and instructions for running the public benchmark and working with authorized study inputs.

