## Additional file 1. Supplementary methods for "Handling missing background CpGs in MSA-based DunedinPACE using 196 paired blood measurements"

### Specimens and reference scores

#### Paired measurements

The parent studies enrolled 166 development and 48 validation participants. The two array matrices contained 164 and 40 paired labels, respectively. Six development and two validation pairs lacked sufficient identity support. The resulting analysis used 158 development and 38 validation pairs. The 10 absent pairs and eight identity exclusions are reported separately in Table S1. Each pair represents two array measurements from the same study specimen.

#### Preprocessing and matching

Start with blood methylation beta values after SeSAMe 1.32.0 quality masking and before imputation. Replicate assays targeting the same canonical CpG were collapsed to the mean of their available beta values. A locus without a valid value remained missing. An assay crosswalk matched the two platforms and the original study identifiers. Analyses used the original development/validation assignments throughout.

#### Reference panel and quantile normalization

The published normalization panel contains 173 scoring and 19,827 background CpGs. The MSA B1 manifest contains 171 scoring and 9,488 background CpGs. Missing scoring CpGs were filled with locus-specific Dunedin Gold values for all methods. For each specimen, beta values were ranked within the chosen panel, ties were assigned their average rank, and the rank was mapped linearly onto the sorted Gold values of the same panel. The published intercept and 173 coefficients yielded the final DunedinPACE score.

#### Two EPICv2 references

The fixed-Gold EPICv2 reference completes all missing values before normalizing the full panel. The observed-background reference uses all available background CpGs and all scoring CpGs after their common missing-value treatment. Both are technical reference scores for method comparison.

### Three MSA methods

#### Observed background and fixed-Gold completion

Method 1 retains observed MSA background CpGs and their corresponding Gold reference values. Method 2 fills each missing background beta with its locus-specific Gold value and normalizes the full panel. Both methods retain the same scoring-site rules.

#### Training target and candidate sensors

Method 3 predicts the marginal distribution of the background block using MSA CpGs. The pre-defined model annotation identifies 10,338 non-scoring target loci. The B1 mask contains one further absent background, cg06076931, which receives its Gold value. Each training target comprises 201 EPICv2 beta quantiles at probabilities 0, 0.005, ..., 1. Missing EPICv2 values in this block were completed with locus-specific Gold before computing quantiles. The accompanying annotation lists 214,731 candidate MSA CpGs and their assay design.

#### Selection, training and prediction

Within each training fold, eligible sensors had at least 95% observed beta values and a standard deviation of at least 0.005. We prioritized sensors by weighted squared correlations with the first five principal components of the centered target curves. Design, mean-beta bin and standard-deviation tertile were used to allocate 3,000 sensor slots. Missing selected-sensor values were filled with the training mean. Centered values were scaled using a minimum standard deviation of 0.02 and projected onto 20 training principal components. Ridge regression of the 201 target quantiles on standardized component scores used a penalty of 0.1 times training sample size. Predicted quantiles were clipped to $[0,1]$ and made nondecreasing.

#### From predicted curves to scores

For $k$ hidden model-target CpGs, $k$ values are interpolated from the curve at $(i + 0.5)/k$, $i = 0, ..., k - 1$. Only their distribution enters quantile normalization. Other missing background values receive Gold.

### Masking, uncertainty and checks

#### Holdout and chip checks

All participant-dependent operations were refitted in each fold. Four out-of-fold development partitions held out one MSA chip at a time. The locked 158-pair model was evaluated on 38 separate pairs. Sensitivity fits additionally excluded training samples sharing any EPICv2 chip with the held-out development set. Each of the four development-chip deletion models was also applied to the same 38 validation pairs. Development and validation used distinct chip sets and recorded EPICv2 lots. The validation group occupied a single MSA chip.

#### Within-specimen masks

In the primary experiment the starting EPICv2 panel contained all scoring and originally observed background CpGs. We masked B1-absent backgrounds, MSA-mounted backgrounds failing QC in the paired MSA measurement, or both. The same EPICv2 scoring inputs were used before and after masking. Method 3 used sensors from the actual paired MSA and interpolated the full-block curve over the hidden eligible subset. Sensitivity analyses began with a 20,000-site Gold-completed panel or additionally assigned Gold to scoring sites missing in paired MSA on both sides of the comparison.

#### Paired metrics and uncertainty

MAE and bias average absolute and signed score differences, respectively. Same-side agreement counts pairs both above 1.0 or both at or below 1.0. Gain and loss count changes in agreement on switching from the comparator to the listed method. Percentile intervals use paired participant resampling with frozen predictions (20,000 draws for direct comparisons and 5,000 for masks, seed 20261207). Pooled draws retain group sizes. Intervals are conditional on the fitted predictions and sampled chips. Interaction contrasts are descriptive. Gaussian density curves use a common bandwidth of 0.04.

#### Public benchmark and reproducibility

Five blood profiles from GSE55763 supplied with DunedinPACE had 19,952 loci in common, including 19,779 backgrounds. The MSA structural mask hid 10,315 backgrounds. Common random masks used 200 draws for the structure-matched count and 150 draws at each of 10%, 25%, 50% and 75% (seed 35271). Low, middle and high Gold masks each hid 10,315 backgrounds. Table S10 reports methods 1 and 2. Additional file 4 includes code, assay annotations, aggregate outputs and a checksum-verified public benchmark.
