## Additional file 2. Supplementary tables for "Handling missing background CpGs in MSA-based DunedinPACE using 196 paired blood measurements": README.txt

The original supplementary workbook preserves its formatting and explanatory notes. The CSV files provide a plain-text export of each worksheet. Read the workbook for column formatting, including percentages.
