## Additional file 3. Supplementary figures for "Handling missing background CpGs in MSA-based DunedinPACE using 196 paired blood measurements"

### Figure S1 Score distributions in paired measurements

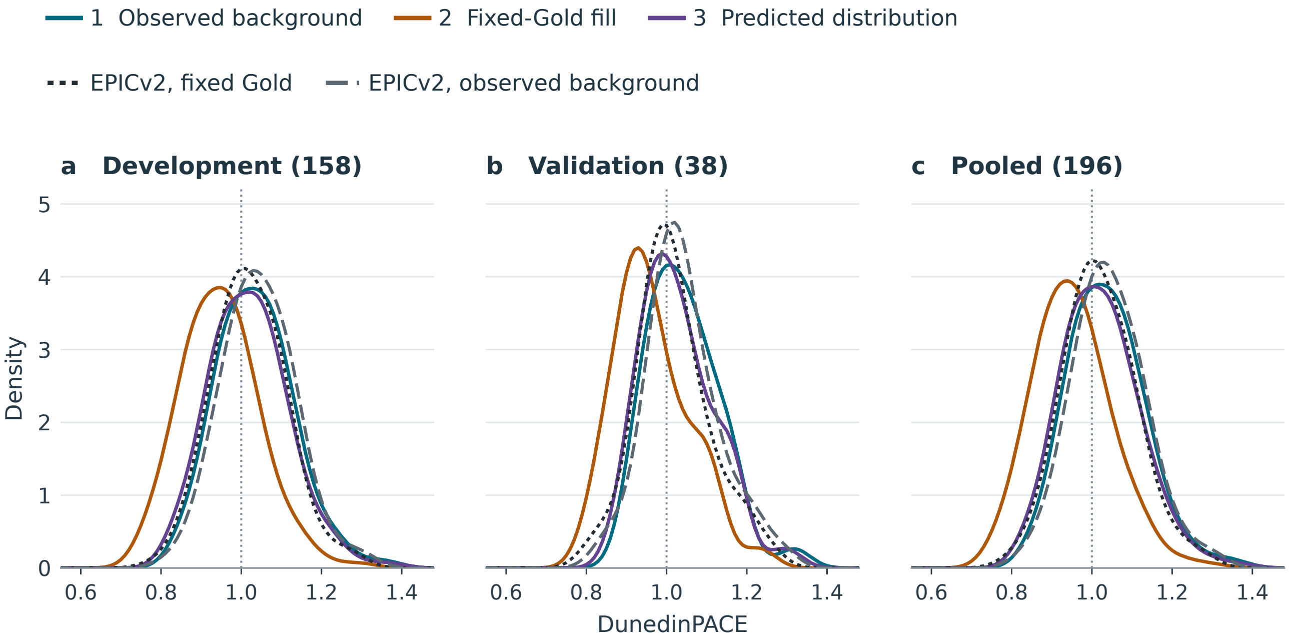


Curves are Gaussian kernel density estimates with a common bandwidth of 0.04. The dotted vertical line marks 1.0. For method 3, development estimates are out-of-fold predictions. Validation estimates use the model fitted on all 158 development pairs. Pooled curves combine these two groups.

### Figure S2 Background masking in public 450K profiles

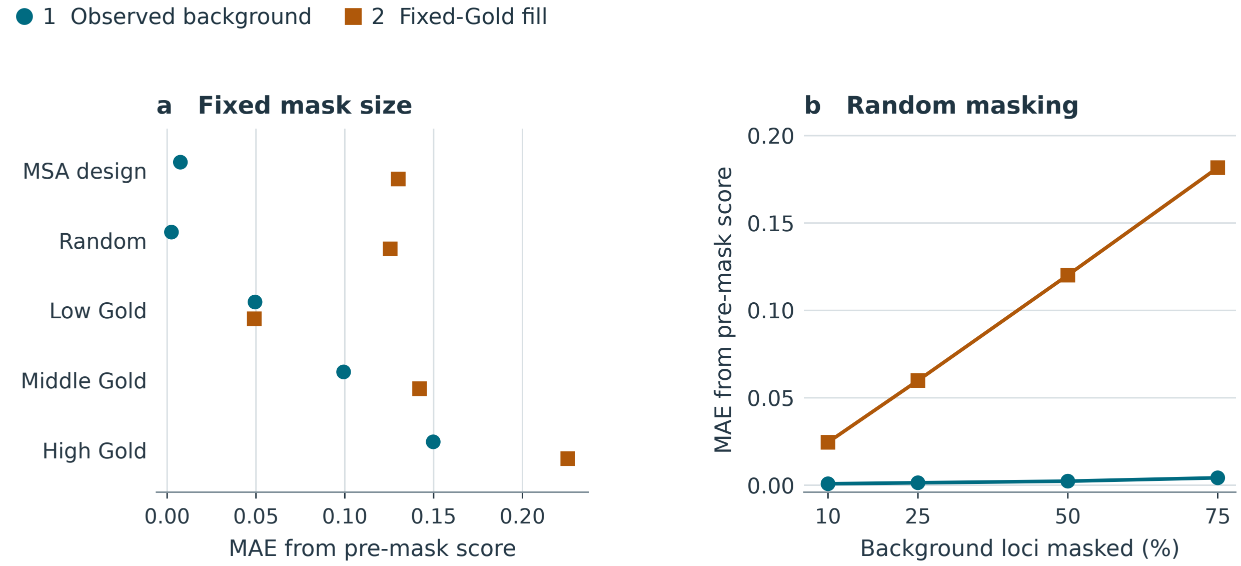



Masks were applied to 19,779 background CpGs observed in all five profiles. In panel a, each mask hid 10,315 loci. With the MSA design mask, MAE was 0.00745 for method 1 and 0.13009 for method 2. With the low-Gold mask, respective MAEs were 0.04946 and 0.04904. Random masks were shared across the five profiles in each draw. Values are means across 200 draws at the matched mask size in panel a and 150 draws per fraction in panel b.
