## Additional file 4. Analysis code and aggregate data for "Handling missing background CpGs in MSA-based DunedinPACE using 196 paired blood measurements": check_aggregates.py

```
"""Compare recomputed group-level outputs to the published numerical tables."""
import argparse
from pathlib import Path
import numpy as np
import pandas as pd

AGG=Path(__file__).resolve().parent/'aggregate'
FILES=['direct','direct_contrasts','mask','mask_contrasts','direct_above_one','training_chip_sensitivity','chip_sensitivity','interaction','reference_interaction','density']
cli=argparse.ArgumentParser(description=__doc__)
cli.add_argument("output",type=Path)
args=cli.parse_args()
for name in FILES:
    actual=pd.read_csv(args.output/f'{name}.csv')
    expected=pd.read_csv(AGG/f'{name}.csv')
    if not actual.columns.equals(expected.columns) or actual.shape!=expected.shape:
        raise ValueError(f'{name}: structure differs')
    for col in expected:
        if pd.api.types.is_numeric_dtype(expected[col]):
            np.testing.assert_allclose(actual[col],expected[col],atol=1e-10,rtol=1e-10,equal_nan=True,err_msg=f'{name}/{col}')
        elif not actual[col].fillna('<missing>').equals(expected[col].fillna('<missing>')):
            raise ValueError(f'{name}/{col}: labels differ')
    print(f'{name}: {len(actual)} aggregate rows verified')
```
