## Additional file 4. Analysis code and aggregate data for "Handling missing background CpGs in MSA-based DunedinPACE using 196 paired blood measurements": figure_source.py

```
from pathlib import Path
import argparse
import matplotlib as mpl

mpl.use("Agg")
import matplotlib.pyplot as plt
from matplotlib import font_manager
from matplotlib.backends.backend_pdf import PdfPages
from matplotlib.lines import Line2D
from matplotlib.ticker import FormatStrFormatter
import numpy as np
import pandas as pd

parser = argparse.ArgumentParser(
    description="Draw the paired-array and within-sample figures from aggregate CSV files."
)
parser.add_argument(
    "--metrics",
    required=True,
    type=Path,
    help="Directory with direct.csv, mask.csv and density.csv",
)
parser.add_argument(
    "--public",
    required=True,
    type=Path,
    help="Public benchmark CSV with the Mask condition column",
)
parser.add_argument(
    "--output",
    required=True,
    type=Path,
    help="Directory for figure and supplement folders",
)
parser.add_argument("--language", choices=["en", "ja"], default="en")
parser.add_argument(
    "--jp-font",
    action="append",
    type=Path,
    default=[],
    help="Optional Noto Sans CJK JP TTF; supply once for each face",
)
args = parser.parse_args()
if args.language == "ja":
    for face in args.jp_font:
        font_manager.fontManager.addfont(str(face))
    font_manager.findfont("Noto Sans CJK JP", fallback_to_default=False)
w_mm = 170 / 25.4
mpl.rcParams.update(
    {
        "pdf.fonttype": 42,
        "font.size": 8.3,
        "axes.labelsize": 8.4,
        "axes.labelcolor": "#263947",
        "axes.edgecolor": "#80909A",
        "axes.linewidth": 0.58,
        "axes.axisbelow": True,
        "axes.spines.right": False,
        "axes.spines.top": False,
        "axes.spines.left": False,
        "axes.titleweight": "bold",
        "axes.titlesize": 9,
        "xtick.color": "#293A46",
        "ytick.color": "#293A46",
        "xtick.labelsize": 7.7,
        "ytick.labelsize": 8,
        "xtick.major.width": 0.55,
        "ytick.major.width": 0.55,
        "xtick.major.size": 2.4,
        "ytick.major.size": 0,
        "text.color": "#203542",
        "legend.frameon": False,
        "figure.facecolor": "white",
        "savefig.facecolor": "white",
        "axes.unicode_minus": False,
    }
)
ms = ["omission", "fixed", "predicted"]
extra = ["epic_fixed", "epic_observed"]
colors = {
    "omission": "#006B81",
    "fixed": "#AF580A",
    "predicted": "#644292",
    "epic_fixed": "#242D34",
    "epic_observed": "#5C6872",
}
shapes = dict(zip(ms, ["o", "s", "D"]))
groups = ["training", "validation", "pooled"]
direct = pd.read_csv(args.metrics / "direct.csv")
mask = pd.read_csv(args.metrics / "mask.csv").query(
    'panel=="eligible" and score_rule=="standard"'
)
dens = pd.read_csv(args.metrics / "density.csv")
public = pd.read_csv(args.public).set_index("Mask condition")
public_cond = [
    "Structure",
    "Random, structure count",
    "Low, structure count",
    "Middle, structure count",
    "High, structure count",
]
pdfmeta = {
    "Author": "Tatsuma Shoji",
    "Creator": "Matplotlib",
    "Subject": "DunedinPACE background normalization",
}


def lang(ja):
    mpl.rcParams["font.family"] = "Noto Sans CJK JP" if ja else "DejaVu Sans"
    return (
        ["開発群（158組）", "検証群（38組）", "全体（196組）"]
        if ja
        else ["Development (158)", "Validation (38)", "Pooled (196)"]
    )


def names(ja):
    return (
        [
            "① 観測背景のみ",
            "② 固定Gold補完",
            "③ 検体別分布予測",
            "EPICv2 固定Gold",
            "EPICv2 観測背景",
        ]
        if ja
        else [
            "1  Observed background",
            "2  Fixed-Gold fill",
            "3  Predicted distribution",
            "EPICv2, fixed Gold",
            "EPICv2, observed background",
        ]
    )


def legend(fig, ja, kind, top):
    labels = names(ja)
    if kind == "density":
        codes = ms + extra
        items = [
            Line2D([], [], color=colors[m], lw=1.65, ls=lines[m], label=labels[i])
            for i, m in enumerate(codes)
        ]
        fig.legend(
            handles=items[:3],
            loc="upper left",
            bbox_to_anchor=(0.067, top),
            fontsize=8.3,
            ncol=3,
            handlelength=1.5,
            handletextpad=0.42,
            columnspacing=1.5,
            borderaxespad=0,
        )
        fig.legend(
            handles=items[3:],
            loc="upper left",
            bbox_to_anchor=(0.067, top - 0.060),
            fontsize=8.3,
            ncol=2,
            handlelength=1.5,
            handletextpad=0.42,
            columnspacing=1.5,
            borderaxespad=0,
        )
    else:
        codes = ms[:2] if kind == "public" else ms
        items = [
            Line2D(
                [],
                [],
                ls="none",
                marker=shapes[m],
                ms=5.3,
                color=colors[m],
                label=labels[i],
            )
            for i, m in enumerate(codes)
        ]
        fig.legend(
            handles=items,
            loc="upper center" if kind == "main" else "upper left",
            bbox_to_anchor=(0.51, top) if kind == "main" else (0.067, top),
            fontsize=8.2,
            ncol=len(items),
            columnspacing=1.35,
            handletextpad=0.28,
            handlelength=1.1,
            borderaxespad=0,
        )


def small_head(ax, letter, title):
    ax.set_title(letter + "   " + title, loc="left", pad=5.7)


def mainfig(ja, within, out):
    gnames = lang(ja)
    data = mask if within else direct
    key = "condition" if within else "epic_reference"
    if within:
        rows = [
            ("structure", "非搭載座位" if ja else "Structurally absent loci"),
            (
                "structure_qc",
                "非搭載座位とQC欠測" if ja else "Structural and QC losses",
            ),
        ]
    else:
        rows = [
            ("fixed", "固定Gold版EPICv2" if ja else "Fixed-Gold EPICv2"),
            ("observed", "観測背景版EPICv2" if ja else "Observed-background EPICv2"),
        ]
    mainx = (
        (
            ["マスク前EPICv2からのMAE", "1.0の上下の保持率（%）"]
            if within
            else ["EPICv2からのMAE", "1.0の上下の一致率（%）"]
        )
        if ja
        else (
            ["MAE from pre-mask score", "Same side of 1.0 (%)"]
            if within
            else ["MAE from EPICv2", "Same side of 1.0 (%)"]
        )
    )
    fig, aa = plt.subplots(
        2, 2, figsize=(w_mm, 3.82), gridspec_kw={"wspace": 0.21, "hspace": 0.72}
    )
    fig.subplots_adjust(
        left=0.172 if ja else 0.190, bottom=0.151, right=0.975, top=0.826
    )
    legend(fig, ja, "main", 0.986)
    for i, (c, tit) in enumerate(rows):
        for j in [0, 1]:
            ax = aa[i, j]
            small_head(ax, "abcd"[i * 2 + j], tit)
            for gnum, g in enumerate(groups):
                ax.axhline(gnum, c="#E6EAED", lw=0.55)
                q = data[(data[key] == c) & (data.group == g)].set_index("method")
                assert all(q.loc[m, "n"] == [158, 38, 196][gnum] for m in ms)
                for k, m in enumerate(ms):
                    score = q.at[m, "mae"] if j == 0 else q.at[m, "agreement"] * 100.0
                    ax.plot(
                        score,
                        gnum + (k - 1) * 0.202,
                        color=colors[m],
                        marker=shapes[m],
                        ms=4.7,
                        ls="none",
                        markeredgecolor="white",
                        markeredgewidth=0.35,
                        zorder=4,
                    )
            ax.set(
                yticks=range(3),
                yticklabels=gnames if j == 0 else [],
                ylim=(2.48, -0.48),
            )
            ax.tick_params(axis="y", pad=2)
            ax.grid(axis="x", color="#D8DFE3", linewidth=0.58)
            if j == 0:
                ax.set(xticks=np.arange(6) * 0.02, xlim=(-0.001, 0.101))
                ax.xaxis.set_major_formatter(FormatStrFormatter("%.2f"))
            else:
                ax.set(xticks=np.arange(50, 101, 10), xlim=(49.2, 100.85))
            if i == 1:
                ax.set_xlabel(mainx[j], labelpad=4)
    title = (
        "Within-sample background masking"
        if within
        else "Paired MSA and EPICv2 measurements"
    )
    fig.savefig(out, metadata=pdfmeta | {"Title": title}, format="pdf")
    plt.close(fig)


lines = {
    "omission": "-",
    "fixed": "-",
    "predicted": "-",
    "epic_fixed": (0, (1.35, 1.4)),
    "epic_observed": (0, (5, 2)),
}


def paragraph(fig, lineset, y, step=0.048):
    for i, line in enumerate(lineset):
        fig.text(0.066, y - i * step, line, fontsize=8.3, va="top", ha="left")


def supplements(ja, out):
    titles = (
        ["図S1   対応測定におけるスコアの分布", "図S2   公開450K検体での背景欠測"]
        if ja
        else [
            "Figure S1   Score distributions in paired measurements",
            "Figure S2   Background masking in public 450K profiles",
        ]
    )
    gnames = lang(ja)
    figsize = (182 / 25.4, 143 / 25.4)
    with PdfPages(
        out, metadata=pdfmeta | {"Title": "Additional file 3. Supplementary figures"}
    ) as pdf:
        fig, axes = plt.subplots(1, 3, figsize=figsize, sharex=True, sharey=True)
        fig.subplots_adjust(left=0.083, right=0.972, top=0.67, bottom=0.32, wspace=0.14)
        fig.text(0.063, 0.943, titles[0], weight="bold", fontsize=13.0, va="top")
        legend(fig, ja, "density", 0.845)
        for i, g in enumerate(groups):
            ax = axes[i]
            for m in ms + extra:
                vals = dens[(dens.group == g) & (dens.series == m)].sort_values("score")
                assert len(vals) == 201
                ax.plot(
                    vals.score,
                    vals.density,
                    color=colors[m],
                    ls=lines[m],
                    lw=1.28 if m not in extra else 1.16,
                )
            ax.axvline(1, color="#81909C", ls=":", lw=0.75, zorder=0.25)
            ax.set(
                xticks=[0.6, 0.8, 1.0, 1.2, 1.4],
                xlim=(0.55, 1.48),
                ylim=(0, 5.20),
                yticks=range(6),
            )
            ax.grid(axis="y", color="#E2E7EB", lw=0.55)
            small_head(ax, "abc"[i], gnames[i])
        axes[0].set_ylabel("密度" if ja else "Density")
        axes[1].set_xlabel("DunedinPACE", labelpad=4)
        caps = (
            [
                "各線は共通の帯域幅0.04で計算したガウスカーネル密度を示す。縦の点線は1.0を示す。",
                "開発群の③はチップ単位の交差検証、検証群の③は開発158組で学習した固定モデルによる。",
                "全体は両群を合わせた記述値である。",
            ]
            if ja
            else [
                "Curves are Gaussian kernel density estimates with a common bandwidth of 0.04. The dotted",
                "vertical line marks 1.0. For method 3, development estimates are out-of-fold predictions.",
                "Validation estimates use the model fitted on all 158 development pairs. Pooled curves combine",
                "these two groups.",
            ]
        )
        paragraph(fig, caps, 0.168, 0.033)
        pdf.savefig(fig)
        plt.close(fig)
        fig, (a, b) = plt.subplots(1, 2, figsize=figsize)
        fig.subplots_adjust(
            left=0.169 if ja else 0.178,
            right=0.962,
            top=0.728,
            bottom=0.392,
            wspace=0.5,
        )
        fig.text(0.063, 0.943, titles[1], weight="bold", fontsize=13, va="top")
        legend(fig, ja, "public", 0.848)
        fixedlabs = (
            ["MSA非搭載", "無作為", "低Gold", "中間Gold", "高Gold"]
            if ja
            else ["MSA design", "Random", "Low Gold", "Middle Gold", "High Gold"]
        )
        for k, (m, f) in enumerate(
            [("omission", "MAE observed"), ("fixed", "MAE fixed")]
        ):
            y = np.arange(5) + (k - 0.5) * 0.24
            a.plot(
                public.loc[public_cond, f].to_numpy(),
                y,
                marker=shapes[m],
                ms=4.5,
                ls="none",
                color=colors[m],
                zorder=3,
            )
            rates = [10, 25, 50, 75]
            b.plot(
                rates,
                [public.loc[f"Random, {rate}%", f] for rate in rates],
                lw=1.35,
                marker=shapes[m],
                ms=4.5,
                color=colors[m],
                clip_on=False,
            )
        a.set(
            yticks=range(5),
            yticklabels=fixedlabs,
            ylim=(4.60, -0.60),
            xlim=(-0.006, 0.237),
            xticks=[0, 0.05, 0.10, 0.15, 0.20],
        )
        a.xaxis.set_major_formatter(FormatStrFormatter("%.2f"))
        a.grid(axis="x", color="#D8DFE3", lw=0.55)
        a.set_xlabel("マスク前からのMAE" if ja else "MAE from pre-mask score")
        small_head(a, "a", "欠測数を固定" if ja else "Fixed mask size")
        b.set(
            xticks=rates,
            xlim=(6, 78),
            ylim=(-0.004, 0.204),
            yticks=[0, 0.05, 0.10, 0.15, 0.20],
        )
        b.yaxis.set_major_formatter(FormatStrFormatter("%.2f"))
        b.grid(axis="y", color="#D8DFE3", lw=0.55)
        b.set_xlabel("背景の欠測率（%）" if ja else "Background loci masked (%)")
        b.set_ylabel("マスク前からのMAE" if ja else "MAE from pre-mask score")
        small_head(b, "b", "無作為欠測" if ja else "Random masking")
        caps = (
            [
                "全5検体で観測された19,779背景CpGを対象とした。aでは10,315座位を隠した。MSA非搭載座位を",
                "隠すと、①と②のMAEはそれぞれ0.00745と0.13009だった。低Gold座位だけを隠すと、①は",
                "0.04946、②は0.04904だった。無作為条件では各回で5検体に同じマスクを適用し、欠測数を",
                "固定した条件は200回、bは欠測率ごとに150回の平均を示した。",
            ]
            if ja
            else [
                "Masks were applied to 19,779 background CpGs observed in all five profiles. In panel a, each",
                "mask hid 10,315 loci. With the MSA design mask, MAE was 0.00745 for method 1 and 0.13009",
                "for method 2. With the low-Gold mask, respective MAEs were 0.04946 and 0.04904. Random",
                "masks were shared across the five profiles in each draw. Values are means across 200 draws",
                "at the matched mask size in panel a and 150 draws per fraction in panel b.",
            ]
        )
        paragraph(fig, caps, 0.245, 0.038)
        pdf.savefig(fig)
        plt.close(fig)


if __name__ == "__main__":
    ja = args.language == "ja"
    folder = args.output
    for name in ["figures", "supplement"]:
        (folder / name).mkdir(parents=True, exist_ok=True)
    mainfig(ja, False, folder / "figures/Figure_1_Paired_arrays.pdf")
    mainfig(ja, True, folder / "figures/Figure_2_Within_sample.pdf")
    supplements(ja, folder / "supplement/Additional_file_3_Figures.pdf")
```
