## Additional file 4. Analysis code and aggregate data for "Handling missing background CpGs in MSA-based DunedinPACE using 196 paired blood measurements": analyze.py

```
"""Internal direct and pseudo-array comparisons from within-study OOF / held-out predictions."""
from pathlib import Path
import argparse

import numpy as np
import pandas as pd
from scipy.stats import rankdata, spearmanr

methods=['omission','fixed','predicted']
scenarios=['structure','structure_qc','qc']
epic_refnames=['fixed','observed']
seed=20261207

def parse():
    cli=argparse.ArgumentParser(description=__doc__)
    cli.add_argument("--inputs",type=Path,required=True)
    cli.add_argument("--work",type=Path,required=True)
    cli.add_argument("--out",type=Path,required=True)
    args=cli.parse_args()
    args.out.mkdir(parents=True,exist_ok=True)
    args.predictions=args.work/"predictions.npz"
    return args

def input_data(args):
    with np.load(args.inputs/"reference.npz",allow_pickle=False) as z:
        gold=z["gold"]; coef=z["weights"]; offset=float(z["intercept"]); probes=z["probes"]
        on=z["msa_on"]; idx=pd.Index(probes).get_indexer(z["score_probes"])
    assert np.all(idx>=0)
    gid=pd.read_csv(args.inputs/"metadata.csv",dtype=str)
    assert gid.pair_key.is_unique
    order=gid.analysis_order.astype(int).argsort().to_numpy()
    assert np.array_equal(gid.analysis_order.astype(int).to_numpy()[order],np.arange(len(gid)))
    with np.load(args.inputs/"betas.npz",allow_pickle=False) as z:
        assert np.array_equal(probes,z["probes"]) and np.array_equal(gid.pair_key,z["pair_keys"])
        msa=z["msa"][order]; epic=z["epic"][order]
    with np.load(args.predictions,allow_pickle=False) as z:
        assert np.array_equal(gid.pair_key,z["pair_keys"])
        curves=z["curves"][order]
    gid=gid.iloc[order].reset_index(drop=True)
    groups=gid.group.replace({"development":"training"}).to_numpy()
    bg=np.ones(len(probes),bool); bg[idx]=False
    target=bg & ~on & (probes!="cg06076931")
    assert target.sum()==10338 and curves.shape==(len(gid),201)
    return gold,coef,offset,idx,bg,on,target,msa,epic,curves,gid,groups

def qn_score(values,ordered_target,scoring,coef,intercept):
    # Apply average-tie rank interpolation without sorting an index for every site.
    x=np.sort(values)
    lower=np.searchsorted(x,scoring,side='left')
    upper=np.searchsorted(x,scoring,side='right')-1
    assert np.all(upper>=lower)
    rank2=lower+upper
    norm=(ordered_target[rank2//2]+ordered_target[(rank2+1)//2])*.5
    return intercept + coef @ norm

def check_ties():
    x=np.array([.1,.1,.1,.2,.3,.3,.6,.9])
    y=np.array([.0,.01,.14,.27,.33,.44,.76,1.0])
    w=np.array([.3,-.2,.7,.1,.9,.1,-.2,.01])
    full=np.interp(rankdata(x,method='average')-1,np.arange(len(x)),y)
    assert abs(qn_score(x,y,x,w,1.) - (1.+w@full))<3e-15
    p=np.array([6,1,5,4,3,7,2,0])
    assert abs(qn_score(x[p],y,x,w,1.) - (1.+w@full))<3e-15

def decimate(curve,k):
    return np.interp((np.arange(k)+.5)/k,np.linspace(0,1,201),curve)

def score_all(data):
    gold,coef,offset,idx,bg,on,historical,msa,epic,curves,_,groups=data
    full=np.sort(gold);n=len(msa)
    dm=np.empty((n,len(methods))); dr=np.empty((n,2))
    masked={};mask_ref={}; counts={}
    for kind in ('eligible','full_gold'):
        for rule in ('standard','shared'):
            mask_ref[kind,rule]=np.empty(n)
            for c in scenarios:
                masked[kind,rule,c]=np.empty((n,len(methods)))
                counts[kind,rule,c]=np.empty((n,2),int)
    for i,(m,e,curve) in enumerate(zip(msa,epic,curves)):
        mfinite=np.isfinite(m);efinite=np.isfinite(e)
        mbase=np.where(mfinite,m,gold);ebase=np.where(efinite,e,gold)
        mo=mfinite|~bg;eo=efinite|~bg
        score=lambda v,t,s: qn_score(v,t,s,coef,offset)
        s=mbase[idx]
        dm[i,0]=score(mbase[mo],np.sort(gold[mo]),s)
        dm[i,1]=score(mbase,full,s)
        complete=mbase.copy()
        complete[historical]=decimate(curve,historical.sum())
        dm[i,2]=score(complete,full,s)
        dr[i,0]=score(ebase,full,ebase[idx]);dr[i,1]=score(ebase[eo],np.sort(gold[eo]),ebase[idx])
        for kind,allowed in [('eligible',eo),('full_gold',np.ones(len(gold),bool))]:
            struct=allowed&bg&~on
            qc=allowed&bg&on&~mfinite
            target=np.sort(gold[allowed])
            for rule in ('standard','shared'):
                base=ebase.copy()
                if rule=='shared':base[idx[~mfinite[idx]]]=gold[idx[~mfinite[idx]]]
                s=base[idx]
                mask_ref[kind,rule][i]=score(base[allowed],target,s)
                for c in scenarios:
                    st=struct if c in ('structure','structure_qc') else np.zeros(len(gold),bool)
                    q=qc if c in ('qc','structure_qc') else np.zeros(len(gold),bool)
                    key=(kind,rule,c); hidden=st|q;kept=allowed&~hidden
                    counts[key][i]=[st.sum(),q.sum()]
                    v=masked[key][i]
                    v[0]=score(base[kept],np.sort(gold[kept]),s)
                    v[1]=score(np.r_[base[kept],gold[hidden]],target,s)
                    h=st & historical
                    if np.any(h):
                        other=np.r_[base[kept],gold[hidden&~h]]
                        v[2]=score(np.r_[other,decimate(curve,h.sum())],target,s)
                    else:v[2]=v[1]
    assert np.isfinite(dm).all() and np.isfinite(dr).all()
    assert np.array_equal(mask_ref['eligible','standard'],dr[:,1]) and np.array_equal(mask_ref['full_gold','standard'],dr[:,0])
    return dm,dr,masked,mask_ref,counts

def summarize(pred,ref,groups,meta,ids,boots,mode,rows,contrast_rows,interaction,chip_rows,maskcounts=None):
    rowscore=np.abs(pred-ref[:,None])
    signed=pred-ref[:,None];side=(pred>1)==(ref[:,None]>1)
    effects={}
    for gr,i in ids.items():
        for j,m in enumerate(methods):
            r=dict(**meta,group=gr,method=m,n=len(i),mae=rowscore[i,j].mean(),bias=signed[i,j].mean(),
                   spearman=spearmanr(pred[i,j],ref[i]).statistic,matches=int(side[i,j].sum()),agreement=side[i,j].mean(),
                   reference_mean=ref[i].mean(),score_mean=pred[i,j].mean())
            if maskcounts is not None:r.update(mean_structure_hidden=maskcounts[i,0].mean(),mean_qc_hidden=maskcounts[i,1].mean())
            rows.append(r)
        for a,b in [(1,0),(2,0),(2,1)]:
            delta=rowscore[i,a]-rowscore[i,b]
            ch=side[i,a].astype(float)-side[i,b]
            d=np.column_stack([delta,100*ch])
            dboot=boots[gr]@d/len(i)
            lo,hi=np.quantile(dboot,[.025,.975],axis=0)
            contrast_rows.append(dict(**meta,group=gr,method=methods[a],comparator=methods[b],n=len(i),delta_mae=delta.mean(),
               ci_low=lo[0],ci_high=hi[0],gains=int((ch>0).sum()),losses=int((ch<0).sum()),
               sign_delta_pp=100*ch.mean(),sign_ci_low=lo[1],sign_ci_high=hi[1],lower_ae_n=int((delta<0).sum())))
            effects[gr,a,b]=(d.mean(axis=0),dboot)
            is_primary=(mode=='direct' or meta.get('panel')=='eligible' and meta.get('score_rule')=='standard' and meta.get('condition') in ('structure','structure_qc'))
            if gr!='pooled' and a==2 and b==0 and is_primary:
                for platform in ['msa_chip','epic_chip']:
                    chips=np.array(groups.iloc[i][platform])
                    unique=np.unique(chips)
                    if len(unique)<2: continue
                    effect=[delta[chips!=x].mean() for x in unique]
                    chip_rows.append(dict(**meta,group=gr,platform=platform,n_chips=len(unique),min_leave_one_chip_delta_mae=min(effect),max_leave_one_chip_delta_mae=max(effect),rows_min=min((chips==x).sum() for x in unique),rows_max=max((chips==x).sum() for x in unique)))
    for a,b in [(1,0),(2,0),(2,1)]:
        e1,eb1=effects['training',a,b];e2,eb2=effects['validation',a,b]
        diff=e2-e1;lo,hi=np.quantile(eb2-eb1,[.025,.975],axis=0)
        interaction.append(dict(**meta,method=methods[a],comparator=methods[b],interaction_delta_mae=diff[0],
                                ci_low=lo[0],ci_high=hi[0],interaction_delta_sign_pp=diff[1],sign_ci_low=lo[1],sign_ci_high=hi[1]))

def bootstrap(ids,nboot):
    rng=np.random.default_rng(seed)
    sampled={k:rng.multinomial(len(ids[k]),np.full(len(ids[k]),1/len(ids[k])),size=nboot).astype(float) for k in ['training','validation']}
    pooled=np.zeros((nboot,len(ids['pooled'])))
    for k in ['training','validation']:pooled[:,ids[k]]=sampled[k]
    return dict(**sampled,pooled=pooled)

def main():
    args=parse();args.out.mkdir(exist_ok=True,parents=True);check_ties()
    data=input_data(args)
    gid,glabels=data[-2:]
    dm,dr,masked,mref,counts=score_all(data)
    ids={gr:np.flatnonzero(glabels==gr) for gr in ['training','validation']};ids['pooled']=np.arange(len(glabels))
    dsum=[];dcontrast=[];inter=[];chips=[];density=[];sides=[];bs=bootstrap(ids,20000)
    for j,name in enumerate(epic_refnames):
        summarize(dm,dr[:,j],gid,dict(epic_reference=name),ids,bs,'direct',dsum,dcontrast,inter,chips)
    for gr,i in ids.items():
        for name,values in [(m,dm[:,j]) for j,m in enumerate(methods)]+[('epic_fixed',dr[:,0]),('epic_observed',dr[:,1])]:
            values_i=values[i]
            sides.append(dict(group=gr,series=name,n=len(i),above_one=int(np.sum(values_i>1)),
                              at_one=int(np.sum(values_i==1)),fraction_above_one=np.mean(values_i>1),
                              mean=np.mean(values_i),median=np.median(values_i),
                              q25=np.quantile(values_i,.25),q75=np.quantile(values_i,.75)))
            grid=np.arange(201)*.01; bw=.04
            ds=np.exp(-.5*((grid[:,None]-values[i])/bw)**2).mean(axis=1)/(np.sqrt(2*np.pi)*bw)
            density.extend([dict(group=gr,series=name,score=x,density=y) for x,y in zip(grid,ds)])
    msum=[];mcontrast=[];bs=bootstrap(ids,5000)
    for (panel,rule,cond),arr in masked.items():
        summarize(arr,mref[panel,rule],gid,dict(panel=panel,score_rule=rule,condition=cond),ids,bs,'mask',msum,mcontrast,inter,chips,counts[panel,rule,cond])
    df=pd.DataFrame(dsum);mf=pd.DataFrame(msum)
    for name,table in [('direct',df),('mask',mf),('direct_contrasts',dcontrast),('mask_contrasts',mcontrast),
                       ('interaction',inter),('density',density),('chip_sensitivity',chips),
                       ('direct_above_one',sides)]:pd.DataFrame(table).to_csv(args.out/(name+'.csv'),index=False)
if __name__=="__main__":
    main()
```
