## Additional file 4. Analysis code and aggregate data for "Handling missing background CpGs in MSA-based DunedinPACE using 196 paired blood measurements": chip_sensitivity.py

```
"""Apply 4 development training-chip perturbations to the same 38 evaluation subjects and dual-chip-purged OOF."""
import numpy as np
import pandas as pd
from analyze import parse,input_data,qn_score,decimate

def main():
    args=parse();data=input_data(args)
    gold,w,offset,idx,bg,on,historical,msa,epic,curves,gid,groups=data
    val=np.flatnonzero(groups=='validation');train=np.flatnonzero(groups=='training')
    rows=[]
    with np.load(args.predictions,allow_pickle=False) as z:
        available=z.files
        print('predictions arrays:',available)
        if 'validation_fold_curves' in available:
            vk=pd.Index(z['validation_keys'].astype(str));order=vk.get_indexer(gid.iloc[val].pair_key)
            assert len(order)==38 and (order>=0).all()
            foldc=z['validation_fold_curves'][:,order,:]
            assert foldc.shape==(4,38,201)
            for fold_id,x in enumerate(foldc):
                rows.extend(compute(val,x,'training_chip_perturbed_validation',f'fit_{fold_id+1}',args,gold,w,offset,idx,bg,on,historical,msa,epic))
        name=next((key for key in ['purged_curve','purged_curves'] if key in available),None)
        if name:
            order=pd.Index(z['pair_keys'].astype(str)).get_indexer(gid.pair_key)
            c=z[name][order]
            assert c.shape==(196,201) and np.allclose(c[val],curves[val])
            rows.extend(compute(train,c[train],'training_dual_chip_purged_oof','pooled_OOF',args,gold,w,offset,idx,bg,on,historical,msa,epic))
    if rows:
        frame=pd.DataFrame(rows)
        frame.to_csv(args.out/'training_chip_sensitivity.csv',index=False)
        print(frame[['assessment','fit','comparison','n','mae_predicted','mae_omission','delta_mae','gain','loss']].to_string(index=False))
def compute(indices,curves,assessment,fit,args,gold,w,offset,idx,bg,on,historical,msa,epic):
    refs={'fixed':[],'observed':[],'structure_qc':[]}
    delivered={key:[] for key in refs};omitted={key:[] for key in refs}
    for i,curve in zip(indices,curves):
        m,e=msa[i],epic[i];mb=np.where(np.isfinite(m),m,gold);eb=np.where(np.isfinite(e),e,gold)
        mr=np.isfinite(m)|~bg;er=np.isfinite(e)|~bg
        def score(v,t,s):
            return qn_score(v,np.sort(t),s,w,offset)
        merged=mb.copy();merged[historical]=decimate(curve,historical.sum())
        p=score(merged,gold,mb[idx]);o=score(mb[mr],gold[mr],mb[idx])
        base=score(eb[er],gold[er],eb[idx])
        for name,ref in [('fixed',score(eb,gold,eb[idx])),('observed',base)]:
            refs[name].append(ref);delivered[name].append(p);omitted[name].append(o)
        h=er&bg&(~on|(on&~np.isfinite(m)));struct=h&historical;kept=er&~h
        refs['structure_qc'].append(base)
        delivered['structure_qc'].append(score(np.r_[eb[kept],gold[h&~struct],decimate(curve,struct.sum())],gold[er],eb[idx]))
        omitted['structure_qc'].append(score(eb[kept],gold[kept],eb[idx]))
    result=[]
    for name in refs:
        r=np.array(refs[name]);p=np.array(delivered[name]);o=np.array(omitted[name])
        ae=np.abs(p-r);be=np.abs(o-r)
        a=(p>1)==(r>1);b=(o>1)==(r>1)
        result.append(dict(assessment=assessment,fit=fit,comparison=name,n=len(r),mae_predicted=ae.mean(),
                           mae_omission=be.mean(),delta_mae=(ae-be).mean(),matches_predicted=a.sum(),matches_omission=b.sum(),
                           gain=(a&~b).sum(),loss=(b&~a).sum()))
    return result
if __name__=='__main__':main()
```
