## Additional file 4. Analysis code and aggregate data for "Handling missing background CpGs in MSA-based DunedinPACE using 196 paired blood measurements": fit.py

```
"""Train fold-specific and locked background quantile predictors using restricted paired inputs."""
import argparse
from pathlib import Path
import warnings
import numpy as np
import pandas as pd
from scipy.linalg import svd, solve
from threadpoolctl import threadpool_limits

ROOT = Path(__file__).resolve().parent
CAP = 3000
def rowstats(x):
    with warnings.catch_warnings():
        warnings.simplefilter('ignore')
        mu=np.nanmean(x,axis=1);sd=np.nanstd(x,axis=1,ddof=1)
    return np.nan_to_num(mu,nan=.5),np.nan_to_num(sd,nan=0),np.isfinite(x).mean(1)

def strata(design,mu,sd,sd_edges):
    b=np.minimum(19,np.maximum(0,(mu*20).astype(int)))
    v=np.searchsorted(sd_edges,sd,side='right')
    return np.array([f'{d}|{bb:02}|{vv}' for d,bb,vv in zip(design,b,v)])

def representative(pool,score,keys,target_counts,cap=CAP):
    ids=np.flatnonzero(pool);n=min(cap,len(ids))
    ideal=target_counts/target_counts.sum()*n
    quota=np.floor(ideal).astype(int)
    for key in (ideal-quota).sort_values(ascending=False,kind='stable').index[:n-int(quota.sum())]:quota.loc[key]+=1
    take=[];unsupported=0.;shortfall=0
    for key,q in quota.items():
        j=ids[keys[ids]==key]
        if not len(j):unsupported+=float(target_counts[key]/target_counts.sum())
        order=np.lexsort((j,-score[j]));take.extend(j[order[:q]].tolist());shortfall+=max(0,int(q)-len(j))
    if len(take)<n:
        rest=ids[~np.isin(ids,take)];order=np.lexsort((rest,-score[rest]));take.extend(rest[order[:n-len(take)]].tolist())
    return np.array(take,dtype=int),dict(n_selected=len(take),unsupported_target_mass=unsupported,quota_fallback=shortfall)

def fit_ridge(x,y):
    xm=x.mean(0); xs=x.std(0); xs[xs<1e-5]=1
    z=(x-xm)/xs; ym=y.mean(0)
    coef=solve(z.T@z+np.eye(z.shape[1])*(len(x)*.1),z.T@(y-ym),assume_a='pos')
    return dict(xmean=xm,xscale=xs,ymean=ym,coef=coef,xmin=x.min(0),xmax=x.max(0))

def predict_ridge(model,x):
    y=(x-model['xmean'])/model['xscale']@model['coef']+model['ymean']
    return np.maximum.accumulate(np.clip(y,0,1),axis=1)
def fit(train, test, sensors, E, gold, off, names, design, epic_design):
    if len(train) < 21 or set(train) & set(test):
        raise ValueError("Require at least 21 training samples and disjoint evaluation rows.")
    def y_for(indices):
        beta = E[off][:,indices]
        return np.quantile(np.where(np.isfinite(beta),beta,gold[off,None]), np.linspace(0,1,201), axis=0).T
    yt=y_for(train)
    gm,gs,ga=rowstats(E[:,train]); targets=off&(ga>=.95)&(epic_design!='unknown')
    edges=np.quantile(gs[targets],[1/3,2/3])
    target_counts=pd.Series(strata(epic_design,gm,gs,edges)[targets]).value_counts().sort_index()
    uy,sy,_=svd(yt-yt.mean(0),full_matrices=False,check_finite=False)
    t=uy[:,:5]; weights=sy[:5]**2/(sy[:5]**2).sum()
    mu=np.empty(len(names));sd=np.empty_like(mu);av=np.empty_like(mu);priority=np.zeros_like(mu)
    for start in range(0,len(names),3500):
        end=min(start+3500,len(names))
        aa=np.array(sensors[start:end,:][:,train],order='C')
        u,d,a=rowstats(aa)
        mu[start:end]=u;sd[start:end]=d;av[start:end]=a
        aa=np.nan_to_num(aa-u[:,None],nan=0.)
        corr=(aa@t)/np.maximum(np.linalg.norm(aa,axis=1)[:,None],1e-12)
        priority[start:end]=(corr**2)@weights
    eligible=(av>=.95)&(sd>=.005)
    keys=strata(design,mu,sd,edges)
    sel, _=representative(eligible,priority,keys,target_counts,cap=3000)
    assert len(set(sel))==3000 and eligible[sel].all()
    m=mu[sel];scale=np.maximum(sd[sel],.02)
    selected=np.array(sensors[sel,:])
    def beta(which):
        raw=selected[:,which]
        return ((np.where(np.isfinite(raw),raw,m[:,None])-m[:,None])/scale[:,None]).T
    x=beta(train)
    _,ss,vt=svd(x,full_matrices=False,check_finite=False)
    assert len(ss)>20
    rot=vt[:20].T
    fitted=fit_ridge(x@rot,yt)
    pp=predict_ridge(fitted,beta(test)@rot)
    assert np.isfinite(pp).all() and (np.diff(pp,axis=1)>=0).all()
    assert np.max(np.abs(pp[0]-predict_ridge(fitted,beta(test[:1])@rot)))<1e-12
    return pp, dict(selected=names[sel],mean=m,scale=scale,rotation=rot,**fitted)

def main():
    cli=argparse.ArgumentParser(description=__doc__)
    cli.add_argument("--inputs",type=Path,required=True)
    cli.add_argument("--work",type=Path,required=True)
    args=cli.parse_args()
    args.work.mkdir(parents=True,exist_ok=True)
    with np.load(args.inputs/"reference.npz",allow_pickle=False) as z:
        gold=z["gold"]; probes=z["probes"]; score=set(z["score_probes"].astype(str))
        off=~z["msa_on"] & ~np.isin(probes,list(score)) & (probes!="cg06076931")
    ed=pd.read_csv(ROOT/"epic_annotation.csv.gz").set_index("locus").design.reindex(probes)
    catalog=pd.read_csv(ROOT/"candidate_annotation.csv.gz")
    names=catalog.locus.to_numpy(dtype=str); design=catalog.design.to_numpy(dtype=str)
    meta=pd.read_csv(args.inputs/"metadata.csv",dtype=str)
    assert meta.pair_key.is_unique and set(meta.group)=={"development","validation"}
    assert len(catalog)==214731 and not score.intersection(names) and off.sum()==10338 and ed.notna().all()
    sensors=np.load(args.inputs/"sensors.npy",allow_pickle=False,mmap_mode="r")
    with np.load(args.inputs/"betas.npz", allow_pickle=False) as z:
        assert np.array_equal(probes,z["probes"]) and np.array_equal(meta.pair_key,z["pair_keys"])
        E=z["epic"].T
    assert sensors.shape==(len(names),len(meta)) and E.shape==(len(probes),len(meta))
    dev=np.flatnonzero(meta.group=="development"); val=np.flatnonzero(meta.group=="validation")
    chip=meta.msa_chip.to_numpy(); echip=meta.epic_chip.to_numpy()
    assert not set(chip[dev])&set(chip[val]) and not set(echip[dev])&set(echip[val])
    curves=np.empty((len(meta),201)); strict=np.empty_like(curves); perturb=[]
    with threadpool_limits(limits=2):
        for chip_id in sorted(set(chip[dev])):
            test=dev[chip[dev]==chip_id]; train=dev[chip[dev]!=chip_id]
            pred,_=fit(train,np.r_[test,val],sensors,E,gold,off,names,design,ed.to_numpy())
            curves[test]=pred[:len(test)]; perturb.append(pred[len(test):])
            strict_train=train[~np.isin(echip[train],np.unique(echip[test]))]
            strict[test],_=fit(strict_train,test,sensors,E,gold,off,names,design,ed.to_numpy())
        pred,model=fit(dev,val,sensors,E,gold,off,names,design,ed.to_numpy())
    curves[val]=pred; strict[val]=pred
    np.savez_compressed(args.work/"model.npz",**model)
    keys=meta.pair_key.to_numpy(dtype=str)
    np.savez_compressed(args.work/"predictions.npz",pair_keys=keys,curves=curves,purged_curve=strict,validation_fold_curves=np.stack(perturb),validation_keys=keys[val])

if __name__=="__main__":
    main()
```
