## Additional file 4. Analysis code and aggregate data for "Handling missing background CpGs in MSA-based DunedinPACE using 196 paired blood measurements": make_reference.py

```
"""Build the full model and MSA B1 membership from two checksum-verified public inputs."""
import argparse
import csv
import hashlib
from pathlib import Path
import subprocess
from tempfile import TemporaryDirectory

import numpy as np

MODEL_HASH = "356f3c311918a9c45233e43ae57aeff202f075d970bab59c863bd67aebbfd781"
B1_HASH = "5d68742193773255cbd7b45ce300117b6e654039ff7a5930dd3f964015bf5665"
EXPORT = """
args <- commandArgs(TRUE)
env <- new.env()
load(args[1], envir=env)
m <- env$mPACE_Models
g <- m$gold_standard_means$DunedinPACE
w <- m$model_weights$DunedinPACE
p <- m$gold_standard_probes$DunedinPACE
s <- m$model_probes$DunedinPACE
stopifnot(length(p)==20000, length(s)==173, !anyDuplicated(p), !anyDuplicated(s),
          all(s %in% p), identical(names(g),p), identical(names(w),s))
writeLines(p, file.path(args[2],"probes"))
writeLines(s, file.path(args[2],"score_probes"))
for(k in c("gold","weights","intercept")) {
   x <- switch(k,gold=g,weights=w,intercept=m$model_intercept$DunedinPACE)
   writeBin(as.double(x),file.path(args[2],k),size=8L,endian="little")
}
"""

def main():
    cli = argparse.ArgumentParser(description=__doc__)
    cli.add_argument("--model", type=Path, required=True)
    cli.add_argument("--manifest", type=Path, required=True)
    cli.add_argument("--out", type=Path, required=True)
    args = cli.parse_args()
    for path, expected in [(args.model, MODEL_HASH), (args.manifest, B1_HASH)]:
        with path.open("rb") as src:
            if hashlib.file_digest(src, "sha256").hexdigest() != expected:
                raise ValueError("Reference checksum differs from the version used for this study.")
    with TemporaryDirectory() as tmp:
        work = Path(tmp)
        subprocess.run(["Rscript", "--vanilla", "-e", EXPORT, str(args.model), tmp], check=True)
        model = {k: np.array((work/k).read_text().splitlines()) for k in ["probes","score_probes"]}
        for k in ["gold","weights","intercept"]:
            model[k] = np.fromfile(work/k, dtype="<f8")
        model["intercept"] = model["intercept"].item()
    with args.manifest.open(encoding="utf-8-sig", newline="") as src:
        reader = csv.reader(src)
        for row in reader:
            if row[:2] == ["IlmnID","Name"]:
                break
        else:
            raise ValueError("Assay header not found")
        on = set()
        for row in reader:
            if row and row[0].startswith("["):
                break
            if len(row)>1 and row[1].startswith("cg"):
                on.add(row[1])
    model["msa_on"] = np.array([p in on for p in model["probes"]])
    if model["msa_on"].sum() != 9659 or sum(s in on for s in model["score_probes"]) != 171:
        raise ValueError("Unexpected MSA B1 coverage")
    with args.out.open("wb") as f:
        np.savez_compressed(f, **model)

if __name__ == "__main__":
    main()
```
