## Additional file 4. Analysis code and aggregate data for "Handling missing background CpGs in MSA-based DunedinPACE using 196 paired blood measurements": reference_sensitivity.py

```
"""Paired reference-rule interaction, retaining both EPIC scores for each participant."""
import numpy as np
import pandas as pd
from analyze import parse, input_data, score_all, bootstrap


def main():
    args = parse()
    data = input_data(args)
    scores, epics, *_ = score_all(data)
    groups = data[-1]
    indices = {g: np.flatnonzero(groups == g) for g in ["training","validation"]}
    indices["pooled"] = np.arange(len(groups))
    draws = bootstrap(indices, 20000)
    rows = []
    for name, j in [("fixed",1),("predicted",2)]:
        err = np.abs(scores[:, j, None] - epics) - np.abs(scores[:, 0, None] - epics)
        sign = ((scores[:, j, None] > 1) == (epics > 1)).astype(float)
        sign -= ((scores[:, 0, None] > 1) == (epics > 1)).astype(float)
        diffs = np.column_stack([err[:,1] - err[:,0], 100 * (sign[:,1] - sign[:,0])])
        for g, idx in indices.items():
            point = diffs[idx].mean(axis=0)
            lo, hi = np.quantile(draws[g] @ diffs[idx] / len(idx), [.025,.975], axis=0)
            rows.append(dict(group=g, method=name, comparator="omission",
                             contrast="observed_EPIC_minus_fixed_EPIC",
                             interaction_delta_mae=point[0], ci_low=lo[0], ci_high=hi[0],
                             interaction_sign_pp=point[1], sign_ci_low=lo[1], sign_ci_high=hi[1]))
    output = pd.DataFrame(rows)
    output.to_csv(args.out / "reference_interaction.csv", index=False)
    print(output.round(6).to_string(index=False))


if __name__ == "__main__":
    main()
```
