## Additional file 4. Analysis code and aggregate data for "Handling missing background CpGs in MSA-based DunedinPACE using 196 paired blood measurements": score_smoke_test.py

```
"""Small deterministic check of the three scoring paths with synthetic beta values."""
import numpy as np
import pandas as pd
from analyze import check_ties, score_all
from fit import fit_ridge,predict_ridge

def main():
    check_ties()
    rng=np.random.default_rng(105)
    # Build toy measurements where each value equals its own reference.
    gold=np.array([.04,.09,.16,.23,.44,.65,.79,.93])
    scored=np.array([1,4]);background=np.ones(8,bool);background[scored]=False
    on=np.ones(8,bool);on[[2,5,7]]=False
    hidden=background&~on
    ref=np.tile(gold,(2,1));msa=ref.copy();msa[:,~on]=np.nan;msa[0,6]=np.nan
    probs=np.linspace(0,1,201)
    # Toy quantiles chosen so the 3 interpolated midpoint values reconstruct the hidden values.
    node=np.r_[0,(np.arange(3)+.5)/3,1]; v=np.r_[gold[2],gold[hidden],gold[7]]
    q=np.tile(np.interp(probs,node,v),(2,1))
    group=np.array(['training','validation'])
    paired=(gold,np.array([.13,-.21]),1.2,scored,background,on,hidden,msa,ref,q,pd.DataFrame(),group)
    scores,refs,masks,baselines,_=score_all(paired)
    np.testing.assert_allclose(scores,refs[:,[0]].repeat(3,axis=1),atol=1e-12)
    for key,value in masks.items():
        np.testing.assert_allclose(value,baselines[key[:2]][:,None].repeat(3,axis=1),atol=1e-12)
    x=rng.normal(size=(35,6));target=np.tile(probs,(35,1))+.005*rng.normal(size=(35,1))
    yp=predict_ridge(fit_ridge(x,target),x[:3])
    assert yp.shape==(3,201) and (yp>=0).all() and (yp<=1).all() and (np.diff(yp,axis=1)>=0).all()
    print('Synthetic scoring, tied ranks, monotonic curves and all mask pathways passed.')
if __name__=='__main__':
    main()
```
