## Additional file 4. Analysis code and aggregate data for "Handling missing background CpGs in MSA-based DunedinPACE using 196 paired blood measurements": verify_scores.py

```
"""Independently reconstruct direct and masked scores using per-locus full-panel ranks."""
import json

import numpy as np
import pandas as pd
from scipy.stats import rankdata

from analyze import input_data, parse


def main():
    args = parse()
    gold, coef, offset, idx, bg, on, legacy, msa, epic, curves, _, labels = input_data(args)
    results = []

    def evaluate(vector, panel):
        data = vector[panel]
        ranks = rankdata(data, method="average") - 1
        normalized = np.interp(ranks, np.arange(len(data)), np.sort(gold[panel]))
        score_positions = np.searchsorted(np.flatnonzero(panel), idx)
        assert np.array_equal(np.flatnonzero(panel)[score_positions], idx)
        return np.dot(coef, normalized[score_positions]) + offset

    def collapse(x, curve, sites):
        completed = x.copy()
        n = sites.sum()
        if n:
            completed[sites] = np.interp((2 * np.arange(n) + 1) / (2 * n),
                                          np.arange(len(curve)) / (len(curve) - 1), curve)
        return completed

    for i, (m, e) in enumerate(zip(msa, epic)):
        all_sites = np.ones(len(m), dtype=bool)
        m_ok = np.isfinite(m)
        e_ok = np.isfinite(e)
        m_filled = np.where(m_ok, m, gold)
        e_filled = np.where(e_ok, e, gold)
        e_panel = e_ok | ~bg
        refs = {"fixed": evaluate(e_filled, all_sites), "observed": evaluate(e_filled, e_panel)}
        curve = curves[i]
        m_score = evaluate(collapse(m_filled, curve, legacy), all_sites)
        for reference, ref in refs.items():
            results.append((labels[i], "direct", reference, "predicted", abs(m_score - ref), (m_score > 1) == (ref > 1)))
        for scenario in ("structure", "structure_qc"):
            hide = e_panel & bg & ~on
            if scenario == "structure_qc":
                hide |= e_panel & bg & on & ~m_ok
            masked = e_filled.copy()
            masked[hide] = gold[hide]
            predicted = evaluate(collapse(masked, curve, hide & legacy), e_panel)
            ref = refs["observed"]
            results.append((labels[i], "mask", scenario, "predicted", abs(predicted - ref), (predicted > 1) == (ref > 1)))
    frame = pd.DataFrame(results, columns=["group","analysis","reference","method","ae","agrees"])
    pooled = frame.copy()
    pooled["group"] = "pooled"
    frame = pd.concat([frame, pooled], ignore_index=True)
    expected = pd.read_csv(args.out / "direct.csv").rename(columns={"epic_reference":"reference"})
    expected["analysis"] = "direct"
    masked = pd.read_csv(args.out / "mask.csv").query('panel=="eligible" and score_rule=="standard"').rename(columns={"condition":"reference"})
    masked["analysis"] = "mask"
    expected = pd.concat([expected, masked], ignore_index=True)
    diff = []
    for key, subset in frame.groupby(["group","analysis","reference","method"]):
        g,k,r,m = key
        row = expected.query('group==@g and analysis==@k and reference==@r and method==@m').iloc[0]
        discrepancy = abs(subset.ae.mean() - row.mae)
        assert discrepancy < 1e-12 and len(subset) == row.n and subset.agrees.sum() == row.matches
        diff.append(discrepancy)
    report = dict(method="full per-site average ranks and full ordered Gold interpolation", groups=len(diff),
                  endpoints_checked=2*len(diff), maximum_mae_discrepancy=max(diff))
    (args.out / "independent_score_check.json").write_text(json.dumps(report, indent=2)+"\n")
    print(report)


if __name__ == "__main__":
    main()
```
