## Additional file 4. Analysis code and aggregate data for "Handling missing background CpGs in MSA-based DunedinPACE using 196 paired blood measurements": public_benchmark.py

```
"""Reproduce the ten aggregate rows of supplementary Table S10 using public inputs."""
import argparse
import csv
import hashlib
import json
from pathlib import Path
import subprocess
import tempfile

import numpy as np
from scipy.stats import spearmanr


HERE = Path(__file__).resolve().parent
HASHES = {
    'model': '356f3c311918a9c45233e43ae57aeff202f075d970bab59c863bd67aebbfd781',
    'example': '9a1d6324166c5ea62a5f2c24282b0bf2498298b05c54227cfcf1bb2feb7da72a',
    'manifest': '5d68742193773255cbd7b45ce300117b6e654039ff7a5930dd3f964015bf5665'}
COLUMNS = ['Mask condition','Samples','Draws','MAE observed','MAE fixed','MAE difference',
           'Bias observed','Bias fixed','Spearman observed','Spearman fixed','Same side % observed',
           'Same side % fixed','Draw delta p05','Draw delta p95','Observed lower error % of masks','Tied masks']


def load_inputs(args):
    for key,expected in HASHES.items():
        with getattr(args,key).open('rb') as f:
            if hashlib.file_digest(f,'sha256').hexdigest() != expected:
                raise ValueError(f'Wrong public input checksum: {key}.')
    with tempfile.TemporaryDirectory() as tmp:
        work=Path(tmp)
        subprocess.run(['Rscript','--vanilla',str(HERE/'read_public_fixture.R'),str(args.model),
                        str(args.example),str(work)],check=True)
        probes=np.array((work/'probes.txt').read_text().splitlines())
        scoring=(work/'scoring.txt').read_text().splitlines()
        gold,weights,intercept,x=[np.fromfile(work/name,dtype='<f8')
                                  for name in ['gold','weights','intercept','betas']]
        x=x.reshape(5,len(probes))
    with args.manifest.open(encoding='utf-8-sig',newline='') as f:
        reader=csv.reader(f)
        for row in reader:
            if row[:2]==['IlmnID','Name']: break
        else: raise ValueError('B1 assay header missing.')
        on=set()
        for row in reader:
            if row and row[0].startswith('['): break
            if len(row)>1 and row[1].startswith('cg'): on.add(row[1])
    complete=np.isfinite(x).all(axis=0)
    assert complete.sum()==19952 and complete[np.isin(probes,scoring)].all()
    probes=probes[complete]
    pos={p:i for i,p in enumerate(probes)}
    sites=np.array([pos[p] for p in scoring])
    bg=np.flatnonzero(~np.isin(probes,scoring))
    off=np.array([p not in on for p in probes])
    assert len(bg)==19779 and off[bg].sum()==10315 and off[sites].sum()==2
    return x[:,complete],gold[complete],weights,intercept.item(),sites,bg,off


def score(x,gold,sites,weights,intercept):
    target=np.sort(gold)
    out=[]
    for row in x:
        ordered=np.sort(row)
        rank2=np.searchsorted(ordered,row[sites],'left')+np.searchsorted(ordered,row[sites],'right')-1
        normalized=(target[rank2//2]+target[(rank2+1)//2])/2
        out.append(intercept+normalized @ weights)
    return np.array(out)


def calculate(x,gold,weights,intercept,sites,bg,off):
    def score_pair(data,mask):
        keep=np.ones(len(gold),bool)
        keep[mask]=False
        assert keep[sites].all()
        filled=data.copy()
        filled[:,mask]=gold[mask]
        obs=score(data[:,keep],gold[keep],np.cumsum(keep)[sites]-1,weights,intercept)
        fixed=score(filled,gold,sites,weights,intercept)
        return [obs,fixed]

    def summarize(label,data,masks,sensitivity=False):
        base=score(data,gold,sites,weights,intercept)
        assert np.allclose(score_pair(data,np.array([],dtype=int)),base,rtol=0,atol=1e-12)
        draws=[]
        for mask in masks:
            result=[]
            for estimate in score_pair(data,mask):
                err=estimate-base
                result.append([np.abs(err).mean(),err.mean(),spearmanr(estimate,base).statistic,
                               ((estimate>1)==(base>1)).mean()])
            draws.append(result)
        measures=np.asarray(draws)
        # The original fixture stored per-method means to seven decimal places.
        # Table S10's MAE difference takes its difference at that stored precision.
        obs,fix=np.round(measures.mean(axis=0),7)
        delta=measures[:,1,0]-measures[:,0,0]
        tied=np.isclose(measures[:,1,0],measures[:,0,0],atol=1e-10)
        extra=[*np.round(np.quantile(delta,[.05,.95]),7),np.mean((delta>0)&~tied),int(tied.sum())]
        if sensitivity: extra=[None]*4  # Not reported for this deterministic sensitivity row.
        return [label,len(base),len(measures),obs[0],fix[0],round(fix[0]-obs[0],7),
                obs[1],fix[1],obs[2],fix[2],obs[3],fix[3],*extra]

    structural=bg[off[bg]]
    k=len(structural)
    same=x.copy()
    same[:,sites[off[sites]]]=gold[sites[off[sites]]]
    rows=[summarize('Structure',x,[structural]),
          summarize('Structure, B1-absent scoring loci filled',same,[structural],True)]
    rng=np.random.default_rng(35271)
    rows.append(summarize('Random, structure count',x,
                          (rng.choice(bg,k,replace=False) for _ in range(200))))
    for rate in [.10,.25,.50,.75]:
        size=round(len(bg)*rate)
        rows.append(summarize(f'Random, {rate:.0%}',x,
                              (rng.choice(bg,size,replace=False) for _ in range(150))))
    ordered=bg[np.argsort(gold[bg])]
    middle=(len(bg)-k)//2
    for label,start in [('Low',0),('High',len(bg)-k),('Middle',middle)]:
        rows.append(summarize(f'{label}, structure count',x,[ordered[start:start+k]]))
    return rows


def verify(rows,table_path):
    table=next(t for t in json.loads(table_path.read_text()) if t['name']=='S10 Public benchmark')
    assert table['columns']==COLUMNS and len(rows)==len(table['rows'])==10
    maximum=0.
    for actual,expected in zip(rows,table['rows']):
        assert actual[0]==expected[0] and len(actual)==len(expected)
        for a,b in zip(actual[1:],expected[1:]):
            if a is None or b is None: assert a is None and b is None
            else: maximum=max(maximum,abs(float(a)-float(b)))
    if maximum>1e-7: raise ValueError(f'Table S10 mismatch: {maximum:g}')
    print(f'All 10 aggregate rows verified. Largest absolute numeric difference: {maximum:g}.')


def main():
    parser=argparse.ArgumentParser(description=__doc__)
    for name in HASHES:
        parser.add_argument('--'+name,type=Path,required=True)
    parser.add_argument('--output',type=Path,required=True,help='Destination aggregate CSV.')
    parser.add_argument('--check',type=Path,default=HERE/'expected.json',
                        help='Packaged aggregate table JSON for cross-checking.')
    args=parser.parse_args()
    rows=calculate(*load_inputs(args))
    verify(rows,args.check)
    with args.output.open('w',newline='',encoding='utf-8') as f:
        writer=csv.writer(f,lineterminator='\n')
        writer.writerow(COLUMNS);writer.writerows(rows)


if __name__=='__main__':
    main()
```
