## Additional file 4. Analysis code and aggregate data for "Handling missing background CpGs in MSA-based DunedinPACE using 196 paired blood measurements": read_public_fixture.R

```
# Extract the public assay and named model in the official reference order.
args <- commandArgs(trailingOnly = TRUE)
stopifnot(length(args) == 3L, requireNamespace("SummarizedExperiment", quietly = TRUE))
work <- args[[3]]
db <- new.env(parent = emptyenv())
load(args[[1]], envir = db)
load(args[[2]], envir = db)
model <- db$mPACE_Models
p <- model$gold_standard_probes$DunedinPACE
s <- model$model_probes$DunedinPACE
g <- model$gold_standard_means$DunedinPACE
w <- model$model_weights$DunedinPACE
b <- SummarizedExperiment::assay(db$example_betas)
stopifnot(length(p) == 20000L, !anyDuplicated(p), length(s) == 173L, !anyDuplicated(s),
          identical(names(g), p), identical(names(w), s), all(s %in% p),
          ncol(b) == 5L, !anyDuplicated(rownames(b)), all(p %in% rownames(b)))
writeLines(p, file.path(work, "probes.txt"))
writeLines(s, file.path(work, "scoring.txt"))
for (key in c("gold", "weights", "intercept", "betas")) {
    value <- switch(key, gold = g, weights = w, intercept = model$model_intercept$DunedinPACE,
                    betas = b[p, , drop = FALSE])
    writeBin(as.double(value), file.path(work, key), size = 8L, endian = "little")
}
```
