## Additional file 4. Analysis code and aggregate data for "Handling missing background CpGs in MSA-based DunedinPACE using 196 paired blood measurements": README.md

# DunedinPACE on MSA — supplementary analysis code

This package supports the paired MSA/EPICv2 and public 450K analyses. Use Python 3.11 or later with NumPy, SciPy, pandas, threadpoolctl and (for figures) Matplotlib. The public benchmark uses Rscript with SummarizedExperiment. Commands are run from the directory containing this file. The supplementary workbook contains the same estimates with reader-facing labels. A Japanese guide accompanies this file.

Run `python paired/score_smoke_test.py` for a synthetic check of all three scoring paths (including ties), the masking rules and monotonic ridge predictions. This synthetic example is a software check and contributes no study subjects.

## Generate the figures from the aggregate results

```bash
python figure_source.py --metrics aggregate --public aggregate/public_replicated.csv --output figures_en --language en
```

Use `--language ja` for Japanese figures. Install Noto Sans CJK JP or provide each face using `--jp-font`. Per-person scores, methylation beta values, sample and chip identifiers and fitted participant-level curves are restricted to local authorized use.

## Recompute the public five-profile benchmark (Table S10)

Download the following three public source files to an `inputs` directory. The programs read their original filenames and verify their SHA-256 digests. The 450K blood specimens originate from GSE55763, public examples GSM1343050–GSM1343054.

| Source | SHA-256 |
|---|---|
| [DunedinPACE model, sysdata.rda](https://raw.githubusercontent.com/danbelsky/DunedinPACE/4b569983543e51d1022aecec9a25e694bb3a336a/R/sysdata.rda) | 356f3c311918a9c45233e43ae57aeff202f075d970bab59c863bd67aebbfd781 |
| [Example beta values, example_betas.rda](https://raw.githubusercontent.com/danbelsky/DunedinPACE/4b569983543e51d1022aecec9a25e694bb3a336a/data/example_betas.rda) | 9a1d6324166c5ea62a5f2c24282b0bf2498298b05c54227cfcf1bb2feb7da72a |
| [MSA B1 manifest, MSA-48v1-0_20102838_B1.csv](https://support.illumina.com/content/dam/illumina-support/documents/downloads/productfiles/infiniummethylationscreening/MSA-48v1-0_20102838_B1.csv) | 5d68742193773255cbd7b45ce300117b6e654039ff7a5930dd3f964015bf5665 |

```bash
python public/public_benchmark.py --model inputs/sysdata.rda --example inputs/example_betas.rda --manifest inputs/MSA-48v1-0_20102838_B1.csv --output public_result.csv
```

All ten rows are checked at the archived precision. The four optional mask-variation fields have no entry for the secondary scoring-site mask. The public data support methods 1 and 2. Paired MSA-wide measurements are required to evaluate method 3.

## Refit and rescore the restricted paired study

Participant-level measurements and metadata are available through the corresponding author subject to the study custodian's conditions. A new fit and validation can be run from the prepared inputs below. They are created by the data custodian from post-QC, pre-imputation beta values and an authorized, independently verified crosswalk. IDAT preprocessing, subject-identity decisions and recruitment are upstream of this release. Use a working directory accessible only to authorized users; the locally generated model and per-person predictions are private intermediates.

1. `paired_inputs/reference.npz` is generated from the checksum-pinned model and manifest above:

```bash
mkdir -p paired_inputs
python paired/make_reference.py --model inputs/sysdata.rda --manifest inputs/MSA-48v1-0_20102838_B1.csv --out paired_inputs/reference.npz
```

2. `paired_inputs/metadata.csv` has one row per verified pair, in the custodian's model-training order. Columns are `pair_key` (unique string), `group` (development or validation), `msa_chip`, `epic_chip`, and `analysis_order` (a zero-based permutation denoting the ordering in the original scoring/crosswalk export). Assay-chip labels may be pseudonymized in a sort-preserving way. Preserve both row orders to reproduce finite-draw resampling intervals. Keep these participant rows private.

3. `paired_inputs/betas.npz` contains `msa` and `epic` as float64 arrays of shape (196,20000) with NaN for unavailable post-QC observations, the official ordered 20,000 `probes` strings and `pair_keys` matching the metadata rows, as Unicode string arrays (not Python objects). Collapse duplicate assays to the mean available beta by canonical CpG. Both platforms must be aligned to the full model. Use C-order or contiguous arrays; the program checks alignment. Of the 173 scoring sites missing values receive their Gold reference in all methods.

4. `paired_inputs/sensors.npy` contains the MSA-wide sensor beta values as float64 with shape (214731,196), NaN for unavailable values. Rows must follow the exact order in `paired/candidate_annotation.csv.gz`; columns follow the paired metadata. The two included annotation files contain only locus names and design labels derived from array assay annotations. Their order is part of the method. They contain no values obtained from participants.

```bash
python paired/fit.py --inputs paired_inputs --work private_fit
python paired/analyze.py --inputs paired_inputs --work private_fit --out recalculated
python paired/chip_sensitivity.py --inputs paired_inputs --work private_fit --out recalculated
python paired/reference_sensitivity.py --inputs paired_inputs --work private_fit --out recalculated
python paired/verify_scores.py --inputs paired_inputs --work private_fit --out recalculated
python check_aggregates.py recalculated
```

The routine refits four development chip-holdout models, a locked full-development model and four stricter development folds withholding either array's evaluation chips. Sensor eligibility, ranking, selection, scaling and PCA use each training fold only. The computation of curves does not use validation EPICv2 beta values. The target block has 10,338 CpGs, with cg06076931 receiving fixed Gold under MSA B1. In the pseudo-MSA experiment the individual curve is pooled over the subset masked in that person's originally observed EPICv2. In the QC-only experiment methods 2 and 3 fill the same loci with fixed Gold.

The aggregate comparator checks all values for Tables S2–S9b and the density curves, permitting numerical floating-point differences of 1e−10. Different BLAS builds can occasionally permute exactly tied selections. The public benchmark independently checks Table S10 against its input hashes. Table S1 describes the source study flow and is supplied as an aggregate from the crosswalk and metadata audit. No public program can independently establish the identity of a restricted study participant. The empirical percentile intervals condition on frozen study-model predictions and retained chips.

## Aggregate file index

| Workbook | Machine-readable file in aggregate/ |
|---|---|
| S1 participant flow | group_audit.csv |
| S2 paired arrays | direct.csv |
| S3 paired method effects | direct_contrasts.csv |
| S4 within-specimen masks | mask.csv |
| S5 paired mask effects | mask_contrasts.csv |
| S6 score distributions | direct_above_one.csv |
| S7 training-chip perturbations | training_chip_sensitivity.csv |
| S8 evaluation-chip deletions | chip_sensitivity.csv |
| S9a group and S9b reference contrasts | interaction.csv and reference_interaction.csv |
| S10 public masks | public_replicated.csv |
| Supplementary Figure S1, smoothed curves | density.csv |

In machine-readable tables, proportions range from 0 to 1, and columns ending in pp (and their confidence bounds) use percentage points. A positive MAE difference favors the comparator. The panel, score rule and method labels are defined in Additional file 1 and in the workbook. This ZIP includes a SHA-256 inventory of its payload.
