## Additional file 4. Analysis code and aggregate data for "Handling missing background CpGs in MSA-based DunedinPACE using 196 paired blood measurements": README_ja.md

# MSA版DunedinPACE　追加ファイル4の利用方法

公開5検体の再解析、群別集計からの作図、利用権限のある対応測定からの3法の再計算を収録した。必要なソフトウェアはPython 3.11以降、NumPy、SciPy、pandas、threadpoolctl、作図用Matplotlibである。公開データの読み込みにはRscriptとSummarizedExperimentを使用する。

小さな合成データで3法のスコア計算、同順位、マスク処理と分位点予測を検算するには、`python paired/score_smoke_test.py` を実行する。この検算用データは研究対象者には含まれない。

## 公開範囲で実行できる操作

`aggregate/` には表S1～S10の群別結果と密度曲線がある。図は次のコマンドで再作成できる。日本語版にはNoto Sans CJK JPのインストール、または `--jp-font` によるフォントファイル指定が必要である。

```bash
python figure_source.py --metrics aggregate --public aggregate/public_replicated.csv --output figures_ja --language ja
```

表S10はDunedinPACE公式パッケージの公開例5検体（GSE55763）に基づく。英語のREADMEに記載した3つの公開ファイル（sysdata.rda、example_betas.rda、MSA B1マニフェスト）をinputsフォルダに置いて次を実行する。ハッシュ値で入力の版を照合し、10条件すべての数値を検算する。公開5検体には対応する実測MSAがないため①と②を比較する。

```bash
python public/public_benchmark.py --model inputs/sysdata.rda --example inputs/example_betas.rda --manifest inputs/MSA-48v1-0_20102838_B1.csv --output public_result.csv
```

## 許可された社内対応データでの再計算

個別データに関する請求は責任著者が受け付け、管理者の条件に従う。管理者がQC後・補完前のβ行列、検体照合記録、チップ情報を用いて入力を準備する。サンプル順序と座位順序をそろえる。IDAT前処理や同一性の判断はデータ管理側の工程である。権限を持つ利用者だけがアクセスできる場所に個別の入力、中間予測、学習済みモデルを保存する。

- `paired_inputs/reference.npz` は、公式モデルとマニフェストを `paired/make_reference.py` に渡して作成する。
- `paired_inputs/metadata.csv` の各行は検体ペア。固有の `pair_key`、`group`（developmentまたはvalidation）、`msa_chip`、`epic_chip`、`analysis_order`（元の集計行順を表す0始まりの順列）を用意する。CSVの行自体は元の学習行順にする。チップラベルを匿名化するときは、チップの並び順を保つ。
- `paired_inputs/betas.npz` の `msa` と `epic` は、196検体×20,000 CpGのfloat64配列。有効な重複アッセイは同じCpGで平均し、測定できなかった値はNaNとする。`probes` は公式座位順、`pair_keys` はCSVと同じ検体順とし、いずれもUnicode配列で保存する。
- `paired_inputs/sensors.npy` は214,731座位×196検体のfloat64配列。座位の順序は同梱の `paired/candidate_annotation.csv.gz`、検体の順序は対応表にそろえる。2つの注釈ファイルに含む情報は座位名とアッセイの設計だけである。

```bash
python paired/fit.py --inputs paired_inputs --work private_fit
python paired/analyze.py --inputs paired_inputs --work private_fit --out recalculated
python paired/chip_sensitivity.py --inputs paired_inputs --work private_fit --out recalculated
python paired/reference_sensitivity.py --inputs paired_inputs --work private_fit --out recalculated
python paired/verify_scores.py --inputs paired_inputs --work private_fit --out recalculated
python check_aggregates.py recalculated
```

この手順で、全9モデルの再学習、背景分布の予測、チップを除いた感度分析、擬似欠測と実測の比較、対応付き区間の推定を行う。検証38組のEPICv2値は、③の学習と予測に使用しない。再計算結果は表S2～S9bと密度曲線の集計ファイルに対して照合する。表S1は管理者の元照合記録と対象者属性に依存する。表S10は公開資料から独立に再計算できる。

集計CSVでは、割合は0から1、「pp」はパーセントポイント。MAE差は当該法から比較法を引いた値である。欠測マスクや補完の定義は追加ファイル1に、各シートとCSVの対応は英語READMEに記載した。ZIP内に検体IDや個別のメチル化値は含まれない。
